# Rapid novelty detection in mouse primary visual cortex

**DOI:** 10.64898/2026.12.10.773010

**Authors:** Daniel P. Montgomery, Tushar Chauhan, Mark F. Bear

**Affiliations:** Department of Brain and Cognitive Sciences, Massachusetts Institute of Technology, Cambridge, MA, United States; Picower Institute for Learning and Memory, Massachusetts Institute of Technology, Cambridge, MA, United States

## Abstract

The ability to rapidly detect novel stimuli is a crucial adaptation for survival. In the mammalian visual system, the primary visual cortex (V1) plays a key role in distinguishing between novel and familiar stimuli. Previous work has shown marked differences in V1 responses to familiar and novel phase-reversing gratings, including changes in peak and steady-state firing rates and in local field potential oscillations. Unaddressed, however, is how fast the familiar-novel discrimination is made. The latency at which differential activity emerges constrains the site of synaptic modification and the earliest availability of novelty information for downstream processing. Using 2-photon calcium imaging and high-density laminar-probe recordings in awake male and female mice, we investigated how quickly V1 responses to familiar and novel stimuli diverge across cortical layers. Differential responses emerged at timescales comparable to first-spike latencies in V1. This rapid divergence was observed across the entire cortical depth, with the earliest differences in layer (L) 2/3, followed by L4 and L5 and then L6. Furthermore, using Information Wavefront Analysis (IWA), a decoding technique that estimates the spread of differential information across time and cortical depth, we demonstrate that novelty can be reliably decoded from multiunit activity as early as 73 ms after stimulus onset, earliest in L2/3. These results show that novelty detection in V1 is remarkably fast and occurs very early in the computational hierarchy.

**Significance Statement:** Rapid recognition of a stimulus as new or familiar is essential for survival. Previous studies have suggested that responses distinguishing novel from familiar stimuli emerge relatively slowly in mouse primary visual cortex. Using calcium imaging and high-density recordings spanning all cortical layers, we show here that responses to novel and familiar stimuli actually diverge almost as soon as visual information reaches the cortex. Our new decoding approach, which tracks how information spreads across cortical depth over time, reveals that novelty can be read out within 73 ms of stimulus onset, occurring earliest in the superficial layers. These results suggest a likely locus of plasticity supporting visual recognition memory.

## Introduction

Rapid detection of novelty is an important evolutionary adaptation found in most successful species. As animals go about their lives, they are bombarded with sensory stimuli. Much of this input has been experienced previously and can safely be discounted as it presents no imminent danger or reward. This tuning-out of familiar information frees up precious computational and metabolic resources for detecting and processing novel stimuli (Laughlin et al., 1998; Lennie, 2003; Gardner et al., 2005). The speed of novelty detection can make the difference between whether the predator feeds or the prey escapes.

The mouse visual system has proven instrumental in uncovering how the mammalian brain processes familiar and novel stimuli. Freely-moving mice spend more time exploring novel objects (Leger et al., 2013) and grating stimuli presented at a novel orientation over familiar objects or orientations (Cooke and Bear, 2015). Similarly, head-fixed mice exhibit orienting behavior (forepaw movement) when presented with a novel phase-reversing grating stimulus compared to a familiar orientation (Cooke et al., 2015). Chronic local field potential (LFP) recordings in layer (L) 4 of the primary visual cortex (V1) have revealed the cortical changes that accompany this orientation-selective habituation. The peak-to-peak magnitude of visually evoked potentials (VEPs) increases progressively as an oriented grating stimulus becomes familiar and returns to baseline when a novel stimulus is presented (Frenkel et al., 2006). Interventional experiments have shown that the mechanisms needed for induction and expression of this stimulus-selective response plasticity (SRP) within V1 are also essential for orientation-selective habituation. Thus, mouse V1 is a site of long-term visual recognition memory formation and storage (Gavornik and Bear, 2014; Cooke et al., 2015).

Although SRP was discovered using VEPs, it is expressed in myriad ways. Familiar stimuli elicit higher peak but lower average firing rates in V1 neurons (Gao et al., 2021; Hayden et al., 2023), a decrease in stimulus-evoked calcium transients of principal cells in L4 and L2/3 (Makino and Komiyama, 2015; Kim et al., 2020), a decrease in calcium responses of parvalbumin-positive (PV+) interneurons and an increase in those of somatostatin-positive (SOM+) interneurons (Makino and Komiyama, 2015; Hayden et al., 2021), and a decrease in high-frequency (60-80 Hz) and an increase in low-frequency (10-30 Hz) LFP oscillatory power (Hayden et al., 2021; Hayden et al., 2023).

Despite these advances, relatively little is known about the temporal dynamics of these familiar-novel differences. In particular, their latency can reveal when and where novelty specific information is available for downstream processing. Interestingly, studies using VEP magnitude readouts have shown that large differences between responses to familiar and novel phase-reversing gratings do not appear at stimulus onset but require at least one phase reversal (Kim et al., 2020; Chaloner and Cooke, 2022).

We therefore posed a simple question: how rapidly do the differential responses to familiar and novel stimuli emerge after stimulus onset in different populations of neurons in V1? We first used 2-photon calcium imaging of genetically defined excitatory populations to measure visually evoked responses at different cortical depths. Contrary to our expectations, familiar and novel responses diverged well before the second stimulus presentation. High-density laminar recordings showed that these differences emerged as early as ∼75 ms after stimulus onset, first in L2/3, then in L4 and L5, and finally in L6, and decoding of multiunit activity placed the earliest novelty information in deep L2/3, which we propose as the site of the earliest synaptic modifications encoding stimulus novelty.

## Materials and Methods

### Mice

All procedures adhered to the guidelines of the National Institutes of Health and were approved by the Committee on Animal Care at MIT, Cambridge, MA, USA. For L2/3 and L4 imaging experiments, EMX1.Cre mice (B6.129S2-Emx1tm1(cre)Krj/J, RRID:IMSR_JAX:005628) and GCaMP6f mice (Igs7tm93.1(tetO-GCaMP6f)Hze Tg(Camk2a-tTA)1Mmay/J, RRID:IMSR_JAX:024108) were obtained from The Jackson Laboratory (Bar Harbor, ME, USA) and crossbred as needed in the animal facility at MIT. Only EMX1.GCaMP6f.tTA triple transgenic mice were used. All EMX1.GCaMP6 mice were fed with a sterile doxycycline food pellet (200 mg/kg, Bio-Serv, Flemington, NJ, USA) until weaned and changed to a normal diet. For acute laminar electrophysiological recordings, we used C57BL/6J mice (RRID:IMSR_JAX:000664; The Jackson Laboratory) bred in the MIT animal colony. Male and female mice were used for all experiments. The familiar-novel differences reported in this study did not differ qualitatively by sex so both were combined, in agreement with previous studies (Fong et al., 2020; Schecter et al., 2023). Animals were housed in groups of 2-5 same-sex littermates after weaning at P21. They had access to food and water *ad libitum* and were maintained on a 12-hour light-dark cycle.

### Surgery

For cranial window implantations for two-photon calcium imaging, P31-79 mice were first injected with 1 mg/kg slow-release Buprenex subcutaneously (s.c.) to provide analgesia. Induction of anesthesia was achieved via inhalation of isoflurane (3% in oxygen) and thereafter maintained via inhalant isoflurane (∼1-2% in oxygen). Prior to surgical incision, the head was shaved and the scalp cleaned with povidone–iodine (10% w/v) and ethanol (70% v/v). Following scalp incision, a lidocaine (1%) solution was applied onto the periosteum, the exposed area of skull gently scraped with a scalpel blade, and a 3 mm craniotomy was made over binocular V1. Next, a sterile 3 mm round glass coverslip (CS-3R-0, Warner Instruments, Hamden, CT, USA) was gently laid on top of the exposed dura mater. The coverslip was secured with cyanoacrylate glue and a titanium head plate was attached to the skull. Once the glue had set, dental acrylic (C&B Metabond Quick Adhesive Cement System, Parkell, NY, USA) was mixed and applied throughout the exposed skull surface. Nonsteroidal anti-inflammatory drugs were administered upon return to the home cage (meloxicam, 1 mg/kg s.c.). Signs of infection and discomfort were carefully monitored. Mice were allowed to recover for at least 3 weeks prior to head-fixation in order to allow time for the window to clear and for the virus to be fully expressed.

Surgical procedures for electrophysiology, including head-plate implantation, the craniotomy over binocular V1 and acute probe insertion on the recording day, were performed as described previously (Hayden et al., 2023).

### Visual stimulus delivery

All visual stimuli consisted of full-field sinusoidal gratings presented at 100% contrast and 0.05 cycles per degree of visual field, phase-reversing at 0.5 Hz, and presented on a computer monitor positioned 25 cm directly in front of the mouse. Visual stimuli were generated using custom Matlab (MathWorks, Natick, MA, U.S.) code, using the PsychToolbox extension (http://psychtoolbox.org) to control stimulus drawing and timing. Grating stimuli spanned the full range of monitor display values between black and white, with gamma-correction to ensure constant total luminance in both grey-screen and patterned stimulus conditions. Display hardware and calibration were as described previously for the imaging (Kim et al., 2020) and electrophysiology (Hayden et al., 2023) setups. Prior to stimulus delivery, mice were acclimated to head restraint in front of a gray screen for a 30-minute session on each of two consecutive days. Following habituation, mice were presented with visual stimuli for five consecutive days.

For calcium imaging experiments, during the first baseline (Day 1) recording session, mice were presented with 10 blocks each of 6 different orientations (15°, 45°, 75°, 105°, 135°, and 165°) of grating stimuli (60 blocks total). These grating stimuli were phase-reversed at 0.5 Hz and each block lasted 8 seconds, for a total of 4 stimulus presentations per block, with 2 seconds of grey screen between each block. Immediately following the baseline recording session on Day 1, and on each of the three subsequent training days (Days 2-4), mice were presented with 5 blocks of 120 phase-reversals (4 min per block) of the grating stimulus at one of these orientations, with 30 seconds of grey screen in between each of the blocks. For each mouse, the same stimulus orientation was used across all four training sessions, with the training orientation counterbalanced across mice. On day 5, mice were again presented with all six stimulus orientations, as was done for the baseline recording. The stimulus orientation that was presented on all four of the training days was considered familiar, and the other 5 were treated as novel. In some experiments, this testing session was repeated 10-15 minutes later and cells were imaged at a new depth. For the baseline and testing sessions, stimulus blocks were pseudo-randomly interleaved such that 3 consecutive presentations of the same stimulus never occurred.

For electrophysiology experiments, mice were presented with a single stimulus orientation (counterbalanced across mice) for days 1-4, with each training session again consisting of 5 blocks of 60 phase-reversals, with 30 second inter-block intervals. On the recording day (day 5), mice were presented with the familiar orientation and an orthogonal novel orientation. These stimuli were presented in 75 blocks each, pseudorandomly interleaved, with each block lasting 8 seconds (4 stimulus presentations) and 2 seconds of grey in between each block.

### In vivo two-photon calcium imaging

Three to four weeks following craniotomy surgery, mice were habituated to the behavior restraint apparatus in front of a gray screen with the objective lens of the two-photon microscope positioned on the head plate for 30 min for two consecutive days before beginning their visual stimulus delivery. A Ti:sapphire laser (Coherent, Santa Clara, CA, USA) was used for imaging at a wavelength of 930 nm. Photomultiplier tubes (Hamamatsu, Japan) and the objective lens (20×, 0.95 NA, XLUMPLFLN, Olympus, Japan) were used to detect fluorescence images. Calcium image recordings were triggered by time-locked TTL pulses generated from USB-1208fs (Measurement Computing, Norton, MA, USA) using the Prairie view and TriggerSync Software (Bruker, CA, USA) and imaged at a frequency of ∼15 Hz. The size of the imaging field of view was ∼600 x 600 µm^2^ at 512 x 512 pixels. L2/3 somas were imaged at a depth of ∼200 µm in V1, L4 somas were imaged at a depth of ∼350 µm.

### Calcium imaging analysis

Acquired time series of calcium imaging files were processed using Suite2p (Pachitariu et al., 2017). All recorded files were registered to stabilize shifts due to animal movement. Regions of interest (ROIs) were automatically detected, then manually curated based on the maximum projection of all frames. Mice were excluded from all further analysis if they had fewer than 100 ROIs within the field of view, as this indicated excessive noise during the recording (this excluded one mouse from the L4 dataset). We extracted the fluorescence of each ROI for all time points. In line with previous work, for each ROI we calculated the estimated true fluorescence of the ROI. This is the measured fluorescence of the ROI minus 7/10ths of the average measured fluorescence of the surrounding neuropil (Chen et al., 2013).

For L2/3,and L4 somas, we used the last second of the inter-block grey period preceding each block to compute the response relative to gray (ΔF/F computed as (F_stim_ – F_preceding_gray_)/F_preceding_gray_). ROIs with a mean F0 below 10 (arbitrary units) were excluded as outliers. Responses to the five novel orientations were averaged to give the novel response. The average population response for each mouse was calculated by averaging ΔF/F over all frames of each block, across blocks, and across all ROIs. For time courses, ΔF/F was averaged across blocks for each ROI at each imaging frame (116-119 frames per 8-s block, depending on the recording’s frame rate), with time measured from the frame closest to block onset, and each ROI’s time course was expressed relative to its value in that first frame.

### Electrophysiology recordings and analysis

Electrophysiological recordings were conducted in awake, head-restrained mice using a 64-channel single-shank silicon probe with 20-µm site spacing (ASSY-77 H3, Cambridge NeuroTech). Recordings were amplified and digitized using the RHD Recording system (Intan Technologies), and sampled at 25 kHz with a 0.1-Hz high-pass and a 7.5-kHz low-pass filter. All analyses were conducted using custom MATLAB code and the Chronux toolbox (Bokil et al., 2010). For LFP analyses, the raw 25-kHz data from each channel were extracted and converted to mV. Then they were down sampled to 1,000 Hz and a third order 1- to 300-Hz Butterworth filter was applied to isolate the LFP frequency band. For all data, the mean of the entire channel’s data was subtracted from each time point to account for any DC offset in the system. Next, the data were locally detrended using the locdetrend function in the Chronux toolbox using a 0.5 s window sliding in chunks of 0.1 s to remove slow non-stationary drifts not fully eliminated by the high-pass filter. Finally, a third-order Butterworth filter was used to notch frequencies between 58 and 62 Hz. Data were extracted from 0 to 2,000 ms after each stimulus event. The first stimulus of each block (block onset) was analyzed separately from stimuli 2-4 (phase reversals), giving 75 onset trials and 225 phase-reversal trials per condition for each mouse. VEP magnitude was measured at the L4 channel (see below) as the difference between the maximum voltage 60-220 ms after stimulus onset and the minimum voltage 40-120 ms after stimulus onset. For display, trial-averaged VEP waveforms were baseline-corrected by subtracting the voltage at stimulus onset. For multiunit activity analyses, the raw 25-kHz data were extracted for each channel. A 60 Hz, 10-dB bandwidth IIR notch filter was applied to each channel, the median value of each channel was subtracted from that channel, and the median value across channels for each time point was subtracted from all channels’ timepoints.

### Current-source density analysis and laminar identification

Current-source density (CSD) analysis on LFP data in V1 was used to identify layer 4 (L4) for each mouse and align our recordings (Mitzdorf, 1985, 1987; Aizenman et al., 1996). The LFP data were temporally smoothed with a 20 ms Gaussian window, then a five-point Hamming window was used to compute the CSD (Ulbert et al., 2001). For each mouse, we identified by visual inspection the channel with the earliest and deepest sink immediately below the superficial source and defined its depth as 0 µm. All other channels were referenced according to that landmark. Thus, superficial channels were above 0 µm and deep channels were below 0 µm, and channels from +400 to −600 µm were included in group analyses. For the sake of reporting in Results, we broke the laminar data into four segments roughly corresponding to each cortical layer (Senzai et al., 2019): L2/3 between +300 and +60 μm, L4 between +60 and −80 μm, L5 between −80 and −300 μm, and L6 between −300 and −500 μm. Layer-averaged VEP and MUAe traces were obtained by averaging all channels within each segment and smoothing with an 8-ms moving average spanning each time point and the following 7 ms. Because this window extends forward in time, the smoothed traces, and therefore the latencies measured from them, are shifted about 3 ms earlier than with a centered window. Absolute latencies should therefore be treated as approximate, whereas comparisons of timing between layers and conditions are unaffected. For heat maps, data were smoothed with a 16.7-ms moving average in time (VEP and MUAe) or a three-channel moving average in depth (CSD).

### Multiunit activity analysis

To measure multiunit activity, we calculated the multiunit activity envelope (MUAe), which provides an instantaneous measure of the number and size of action potentials of neurons in the vicinity of the electrode tip without the requirement of setting an arbitrary threshold level (Legatt et al., 1980; Brosch et al., 1995; Super and Roelfsema, 2005). MUAe was calculated by applying a third order bandpass (500-5000 Hz) Butterworth filter to the common median referenced data to isolate spiking unit activity. Next, the signal was full-wave rectified (absolute value; units of mV). Finally, a third order low pass (<250 Hz) Butterworth filter was applied to smooth the signal and the data were down sampled to 1,000 Hz to align with local field potential data. For each channel and mouse, trial-averaged MUAe was z-scored using the mean and standard deviation of the trial-averaged MUAe over the first 30 ms after block onset, before visually evoked activity, pooled across familiar and novel blocks. Phase-reversal responses were z-scored using the same baseline.

### Decoding Analysis

To track the spatiotemporal progression of stimulus-related information across cortical depth, we developed Information Wavefront Analysis (IWA), a decoding framework designed to measure how quickly familiarity/novelty information accumulates at different laminar levels. IWA uses z-scored MUA signals at each channel, subsampled to 500 Hz and restricted to a 40–90 ms post-stimulus window spanning the onset of visually evoked activity in V1. Rather than fixed-window decoding, we used time bins of progressively increasing width (2-50 ms), anchored at 40 ms post-stimulus. This expanding-bin scheme tracks how classification performance changes as more temporal information is integrated, reflecting the speed of information accumulation at each depth.

For every depth and bin width, each of the 150 block-onset epochs (75 familiar, 75 novel) were classified as familiar or novel using a Quadratic Discriminant Analysis (QDA) binary decoder with five-fold cross-validation. Decoding settings were held constant across depths and bin widths. Decoding performance was expressed as the relative increase in accuracy over a permuted chance baseline (50 permutations of the trial labels), with models trained separately for each animal. Significance was assessed by permutation testing at each depth-time coordinate. Non-significant points were set to their baseline value, so that the baseline-corrected score is exactly zero wherever decoding did not exceed chance. These masked maps were then averaged across animals to obtain a group decoding map.

To quantify temporal dynamics across the population, we defined the Wavefront Index (WI) for each depth and bin width as the decoding score normalized to the maximum score of the group map across all depths and time-bins within the 40–90 ms window. Normalizing across time bins isolates the relative temporal buildup of information, independent of absolute performance levels. We then drew contours connecting points in time and depth that share identical WI values (e.g., 20%, 40%, 60%, 80%). These wavefronts map the spatiotemporal evolution of decoding strength, showing how quickly familiarity-relevant information becomes available at each depth. The decoding algorithm was adapted from Chauhan et al. (2023), and analyses were implemented in Python 3.12 (scikit-learn 1.4.0).

### Experimental design and statistical analysis

Familiar and novel responses were compared within animals. Calcium imaging data were obtained from 5 mice for L2/3 and 4 mice for L4; electrophysiological recordings were obtained from 9 mice (two additional mice were excluded due to cortical damage at the recording site). Numbers of ROIs are given in the figure legends. Statistical analyses were performed in GraphPad Prism (version 9.5). All data are expressed as the mean ± SEM and n represents individual animals unless noted otherwise. Student’s two-tailed paired *t*-tests were calculated for comparisons between conditions. Effect sizes for these comparisons are given as Cohen’s *d*_z_, the mean of the paired differences divided by their standard deviation. Time courses of familiar and novel responses were compared at each time point with paired *t*-tests (uncorrected for multiple comparisons), across ROIs for calcium imaging and across mice for electrophysiology, and the latency of a familiar-novel difference was taken as the first time point at which this comparison was significant. *p* < 0.05 was used as the threshold for statistical significance for all parametric comparisons and exact values are presented within the results section.

## Results

### Principal cells in L2/3 and L4 are more active during novel stimulus viewing

It has previously been demonstrated that calcium responses of excitatory cells in L2/3 and L4 of V1 are reduced when animals view familiar stimuli relative to novel stimuli (Makino and Komiyama, 2015; Kim et al., 2020). However, these studies did not examine the time-course of the evoked response. Specifically, they do not report when differential responses to familiar and novel stimuli emerge after stimulus *onset*. To directly address this question, we compared how populations of excitatory neurons in L2/3 and L4 respond to the onset of familiar and novel visual stimuli.

GCaMP6f was genetically expressed in principal cells throughout the cortex by crossing Emx1-Cre mice with a GCaMP6f.tTA line, which has previously been shown to produce mice with normal visual responses and normal SRP (Kim et al., 2020). Mice were implanted with a 3 mm cranial window above V1, and after 3 weeks of recovery, were habituated to head fixation (**Fig 1A**). They then underwent an SRP protocol in which they viewed full-field, sinusoidal phase-reversing grating stimuli (100% contrast, 0.05 cpd). The same grating orientation was viewed for 4 days (**Fig 1B**). To be consistent with the design of previous SRP experiments, the session for each day was organized into 5 blocks, each block consisting of 120 phase reversals (4 min per block). On the fifth ‘test’ day the animals were shown the familiar and several novel orientations while the activity of principal cells was imaged. To estimate responses to stimulus onset, we replaced the five long blocks with multiple short blocks. The test stimuli consisted of phase-reversing gratings at 6 different orientations, presented in 10 blocks of 4 stimuli each (the block onset followed by 3 phase-reversals, **Fig 1C**). To account for the relatively slow temporal dynamics of GCaMP, the stimuli were presented at 0.5 Hz.

**Figure 1.**
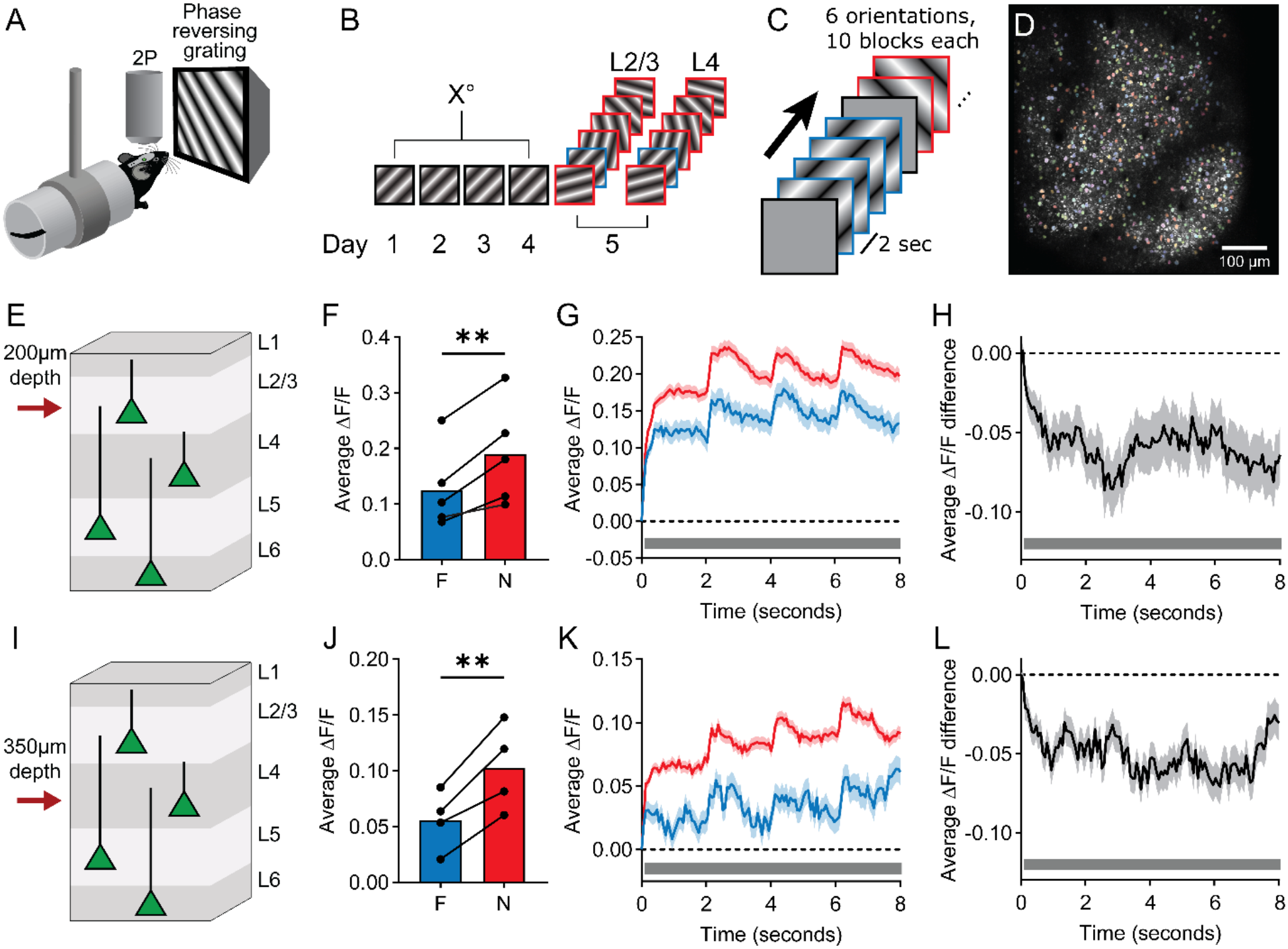
Excitatory cell populations in L2/3 and L4 rapidly exhibit greater calcium responses to novel than familiar visual stimuli. (**A**) We recorded calcium responses of excitatory cells in L2/3 and L4 of V1 in awake, head-fixed mice in response to phase-reversing sinusoidal grating stimuli. (**B**) Experimental time course. On days 1-4, mice passively viewed full field, sinusoidal grating stimuli at a single stimulus orientation for 20 minutes each day. On day 5, mice viewed the familiar stimulus orientation (blue) randomly interleaved with 5 novel stimuli (red). (**C**) Familiar and Novel stimuli were presented in 8 second blocks at 0.5 Hz (i.e. 2 seconds per stimulus), with a 2 second grey period between blocks. Each of the 6 stimulus orientations was presented for 10 blocks. (**D**) Example field of view of excitatory cells in L2/3 for one mouse. Colored patches indicate ROIs corresponding to individual neurons. (**E**) Imaging schematic. GCaMP6f was expressed in excitatory neurons across all layers of cortex using a transgenic mouse line with expression limited to Emx1-expressing principal cells. L2/3 neurons were imaged 200 µm below pia. (**F**) Average L2/3 activity by mouse. The visually evoked Ca^2+^ responses for L2/3 (averaged across all cells for each mouse) were smaller for familiar (blue) than novel (red) stimulus orientations. *n* = 5 mice. (**G-H**) Time course of Ca^2+^ responses across all L2/3 neurons during familiar and novel stimulus blocks. The familiar-novel difference showed a statistical difference (indicated by grey shaded line at the bottom of each plot) by the third imaging frame of the block, ∼134 ms after block onset. *n* = 1524 ROIs. (**I**) L4 excitatory cells were imaged during visual stimulus presentation at a depth of 350 µm immediately following the L2/3 imaging session on day 5. (**J**) The visually evoked Ca^2+^ responses for L4 (averaged across all cells for each mouse) were also smaller for familiar (blue) than novel (red) stimuli. *n* = 4 mice. (**K-L**) The familiar-novel difference for L4 neurons also showed a statistical difference by the third imaging frame of the block, ∼134 ms after block onset. *n* = 1459 ROIs. (**F, J**) Dots indicate individual mice, bars indicate average population response across mice. ** indicates *p* < 0.01. (**G, K**) Solid red and blue lines are average ΔF/F ± SEM for all cells across all mice. (**H, L**) Solid black lines are average ΔF/F ± SEM of the familiar-novel difference for all cells across all mice. (**G, H, K, L**) Grey shaded bars at the base of each plot indicate times with statistically significant familiar-novel differences (paired *t*-test across ROIs, uncorrected for multiple comparisons, *p* < 0.05).

The calcium responses of neurons in L2/3 and L4 were recorded by imaging at a depth of 200 µm and 350 µm, respectively (**Fig 1D**). As expected from previous work (Makino and Komiyama, 2015), the average response of the excitatory population of cells in L2/3 (**Fig 1E**) was diminished for familiar relative to novel stimuli (**Fig 1F**, day 5 familiar average ΔF/F = 12.7% ± 3.3%; day 5 novel average ΔF/F = 19.0% ± 4.2%; paired *t*-test, *t*(4) = 5.09, *p* = 0.0071, *d*_z_ = 2.27; *n* = 5 mice). Notably, the difference between familiar and novel responses emerged rapidly after stimulus onset, reaching statistical significance by the third imaging frame (∼134 ms) following the very first stimulus of each block (**Fig 1G-H**). This result was surprising given previous findings that familiar/novel differences in the VEPs measured in L4 are not apparent until the second stimulus presentation within a block (Kim et al., 2020; Chaloner and Cooke, 2022).

Therefore, we next looked at responses from cells in L4 of V1 (**Fig 1I**). As expected from previous work (Makino and Komiyama, 2015; Kim et al., 2020), we again observed a greater calcium response to novel stimuli than familiar stimuli (**Fig 1J**, day 5 familiar average ΔF/F = 5.6% ± 1.3%; day 5 novel average ΔF/F = 10.2% ± 2.0%; paired *t*-test, *t*(3) = 5.92, *p* = 0.0096, *d*_z_ = 2.96; *n* = 4 mice). Here, too, we observed a rapid divergence in the familiar and novel responses within a block, with the difference emerging by the third imaging frame (∼134 ms) after the first stimulus onset (**Fig 1K-L**). These findings indicate that L2/3 and L4 responses show a signature of visual recognition very rapidly following stimulus onset.

### VEP differences show depth-dependent timing at block onsets but are synchronous at phase-reversals

While calcium imaging revealed a more rapid divergence between familiar and novel stimuli than previously appreciated, the relatively slow speed of calcium transients makes the approach poorly suited to determining the precise latency of stimulus-specific responses. To tackle this question, we therefore turned to electrophysiological recordings using high-density laminar probes. Head-fixed mice underwent a similar SRP protocol as described above, viewing phase-reversing grating stimuli at the same orientation for 4 days (**Fig 2A**). On the 5th day, a craniotomy was performed over the visual cortex and a 64-channel silicon laminar probe was lowered into V1b, with recording channels spanning all cortical layers (**Fig 2B**). LFP and unit activity were then recorded as mice viewed the familiar stimulus orientation, along with a single novel orientation. We again used a large number of short blocks in order to isolate the onset response. First, we computed the VEPs from each electrode in response to all stimuli (**Fig 2C**) and used these to perform current source density (CSD) analysis using the method outlined in Mitzdorf (1985) (**Fig 2D**). The electrode corresponding to L4 for each mouse was identified based on the earliest current sink in the CSD and was used to align depths across mice. We then measured the multiunit activity (MUA) across all cortical depths (**Fig 2E**). Based on Senzai et al. (2019), the current sinks in L4 and at the L5/6 border in the CSD, along with the peak in MUA in L5, were used to assign approximate borders between layers.

**Figure 2.**
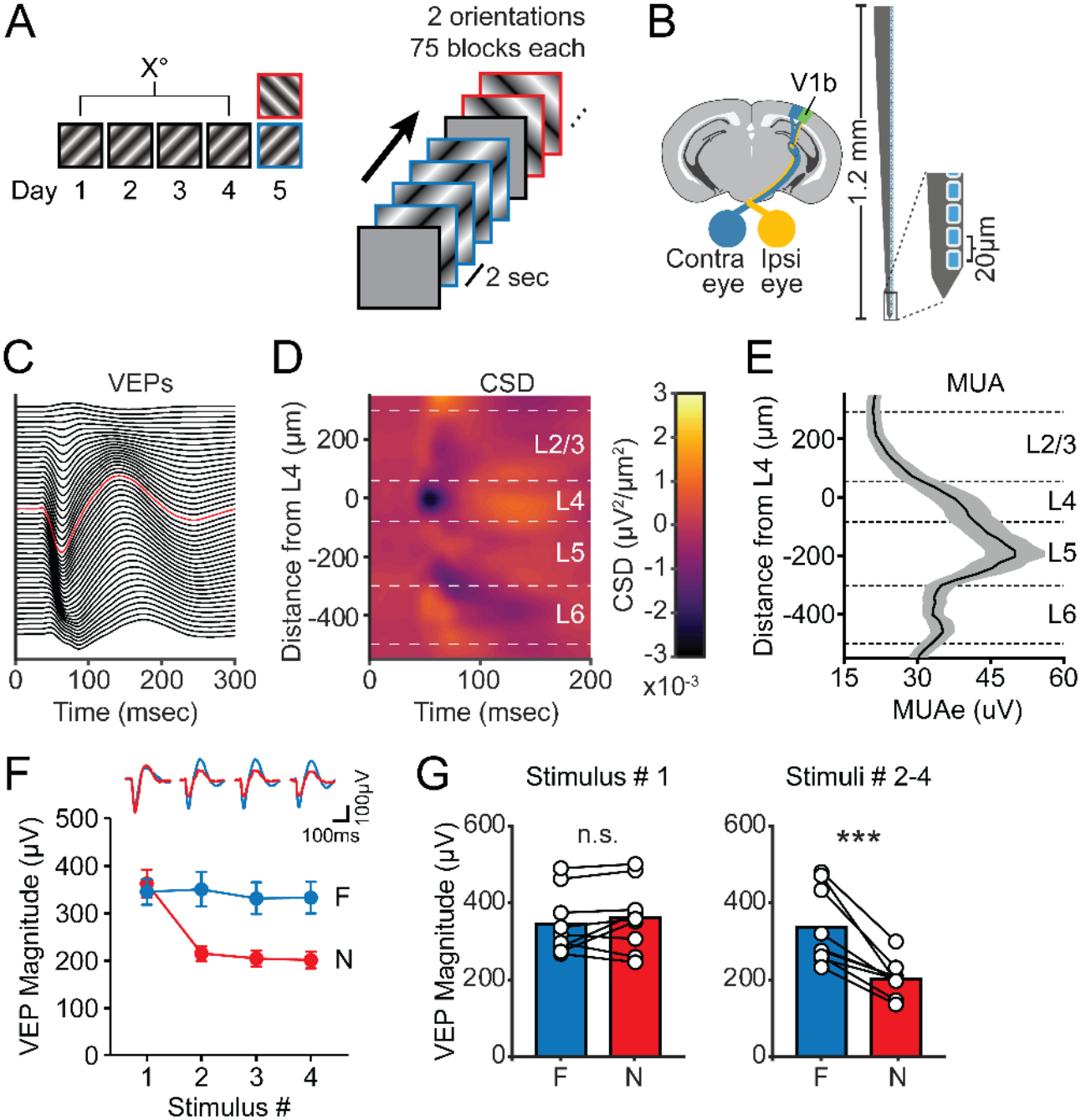
VEP magnitude is unaffected by familiarity until the second stimulus in a block. **(A**) Experimental timeline. Mice viewed full-field phase-reversing grating stimuli at a constant orientation for 4 days (5 blocks/day, 200 stimuli/block). On day 5, mice viewed blocks using the familiar (blue) stimulus orientation pseudorandomly interleaved with blocks using a novel (red) orientation (75 blocks of each, 4 stimuli/block). (**B**) 64-channel silicon probes with recording electrodes spanning the depth of cortex were lowered into V1b to acutely record visually evoked responses following SRP. (**C**) Plot of the visually-evoked potentials (VEPs) recorded from each electrode, averaged across all stimuli and mice. The L4 VEP is indicated in red. (**D**) Plot of average current source density (CSD) across mice for all stimuli. CSD analysis was used to identify L4 and align recordings across mice by identifying the electrode with the earliest current sink. Dark colors indicate current sinks, and light colors indicate current sources. (**E**) Plot of average multiunit activity (MUA) recorded from each electrode across mice in the first 30 ms after block onset, before visually evoked activity. Approximate boundaries between each cortical layer were identified based on current sinks in L4 and at the L5/L6 border (**D**), and the peak in MUA in L5 (**E**). (**F-G**) L4 VEP magnitudes for familiar (F) and novel (N) stimuli. VEP magnitude (calculated as the positive minus negative peak) does not differ between familiar and novel for the first stimulus of the block, but is smaller for novel stimuli for each subsequent stimulus. (**F**) shows average magnitude **±** SEM across mice for each stimulus of the block, with average VEP waveforms overlaid above. White circles in (**G**) indicate average VEP magnitudes for individual mice. *** indicates *p* < 0.001. *n* = 9 mice.

Previous studies of SRP have suggested that L4 VEP potentiation is not observed immediately follow block onset, requiring at least one phase-reversal of the stimulus (Kim et al., 2020; Chaloner and Cooke, 2022). To corroborate these findings, we compared VEPs recorded from the electrode closest to the L4 sink (indicated in red in **Fig 2C**) for familiar and novel stimuli. The VEP magnitude (calculated as the voltage difference between the VEP positivity and the VEP negativity, **Fig 2F**) for familiar and novel gratings was not different for the block onset (paired *t*-test, *t*(8) = 1.28, *p* = 0.23, *d*_z_ = 0.43; *n* = 9 mice), but was significantly different for the subsequent phase reversals (stimuli 2-4 of each block; paired *t*-test, *t*(8) = 5.36, *p* = 0.00068, *d*_z_ = 1.79, **Fig 2G**), consistent with previous results using chronic VEP electrodes implanted in L4 (e.g., Frenkel et al., 2006; Cooke et al., 2015).

The delayed emergence of familiar-novel differences for VEP magnitudes conflicts with our Ca^2+^ imaging recordings from L2/3 and L4, which found differences following block onset and before the first phase-reversal (**Fig 1**). Because Ca^2+^ dynamics are a continuous measure while VEP magnitudes constitute a discrete readout, we sought to resolve this inconsistency by analyzing the continuous VEP waveform, which offers better temporal resolution than Ca^2+^ imaging. By separately analyzing LFP responses to stimulus onsets (**Fig 3A-C**) and phase reversals (**Fig 3D-F**), we were able to compare how the shape of the VEP differed for familiar and novel responses for each type of stimulus. We found that relative to familiar stimuli, the onset response to novel stimuli showed a slight broadening of the negative-going component of the VEP (**Fig 3B**). To quantify this, we averaged the voltage traces from the electrodes assigned to each cortical layer and compared the familiar and novel responses across time (**Fig 3C**). We found significant familiar-novel differences in the VEP waveform, emerging earliest in L2/3 (75 ms after presentation, **Fig 3Ci**) and L4 (78 ms, **Fig 3Cii**), and slightly later in L5 (98 ms, **Fig 3Ciii**) and L6 (114 ms, **Fig 3Civ**). Our analysis of LFP responses to phase reversal (stimuli 2-4 of the block) matched what has previously been reported (Hayden et al., 2023)—namely, that phase reversals of familiar stimuli elicited larger VEP negativities and positivities than novel stimuli across most cortical layers (**Fig 3E**). The familiar-novel difference emerged nearly simultaneously at the start of the VEP negativity in L2/3 (46 ms after presentation, **Fig 3Fi**), L4 (45 ms, **Fig 3Fii**), and L5 (45 ms, **Fig 3Fiii**), but was delayed until the VEP positivity for L6 (113 ms, **Fig 3Fiv**).

**Figure 3.**
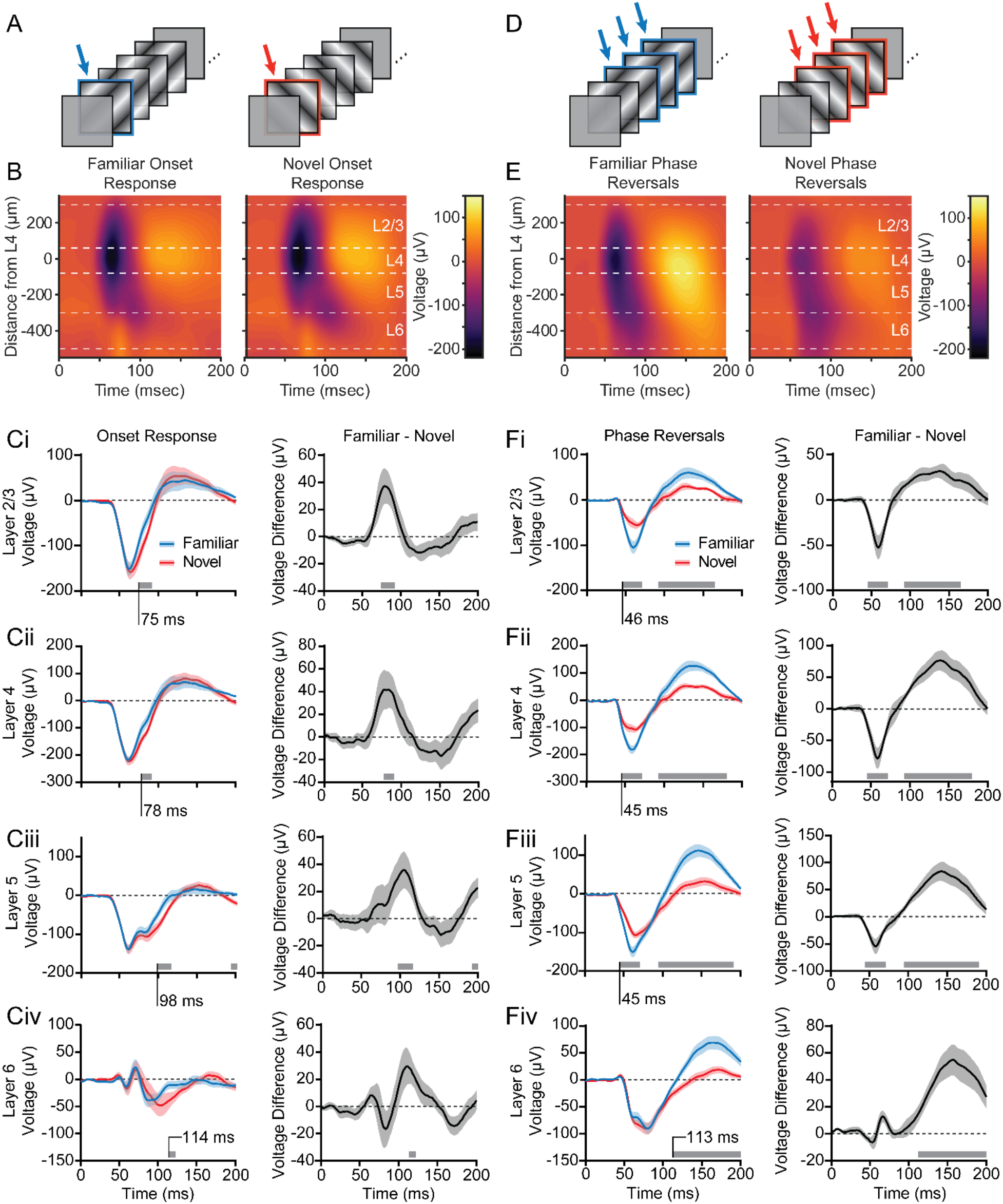
VEP waveforms for familiar and novel stimuli differ on the very first stimulus of a block across cortical layers. (**A**, **D**) VEPs elicited by familiar (blue) and novel (red) stimuli were compared for either the first stimulus of each block (**A**, onset response) or the average of stimuli 2-4 of each block (**D**, phase reversals). (**B, E**) Plots of VEPs across cortical layers for the onset response (**B**) and phase reversals (**E**). Familiar responses are on the left, novel responses are on the right. Dark colors indicate VEP negativity, light colors indicate VEP positivity. Approximate layer boundaries are indicated by white dashed lines, with layer labels on the right. VEPs are largest in L4, but broadly similar in neighboring layers for both the onset response (**B**) and phase reversals (**E**). (**C, F**) Average VEP waveforms **±** SEM across all mice for onset responses (**C**) and phase reversals (**F**). Each row uses the average VEP from all electrodes within L2/3 (**Ci, Fi**), L4 (**Cii, Fii**), L5 (**Ciii, Fiii**), and L6 (**Civ, Fiv**). Subplots on the left show familiar (blue) and novel (red) VEPs, and subplots on the right show the familiar-minus-novel difference (grey). Time periods of at least 8 ms with a statistically significant familiar-novel difference (paired *t*-test across mice, uncorrected for multiple comparisons, *p* < 0.05) are indicated by the grey bars at the base of each plot in (**C**) and (**F**). *n* = 9 mice.

### Differences in multiunit activity for familiar and novel onset responses emerge earliest in superficial cortical layers

We next sought to understand how these changes in VEP dynamics across cortical layers reflect changes in neuronal spiking in these layers. To measure spiking activity in V1, we calculated the MUA envelope for each recording channel for the 200 ms period following block onset (**Fig 4A-C**) or stimulus phase-reversals (**Fig 4D-F**). To account for the large disparity in firing rates across cortical layers (**Fig 2E**), we *z*-scored the MUA of each channel (zMUA) relative to its baseline in the first 30 ms after block onset, before visually evoked activity. Visual stimuli elicited a large increase in zMUA across cortical layers for both onset responses and phase reversals.

**Figure 4.**
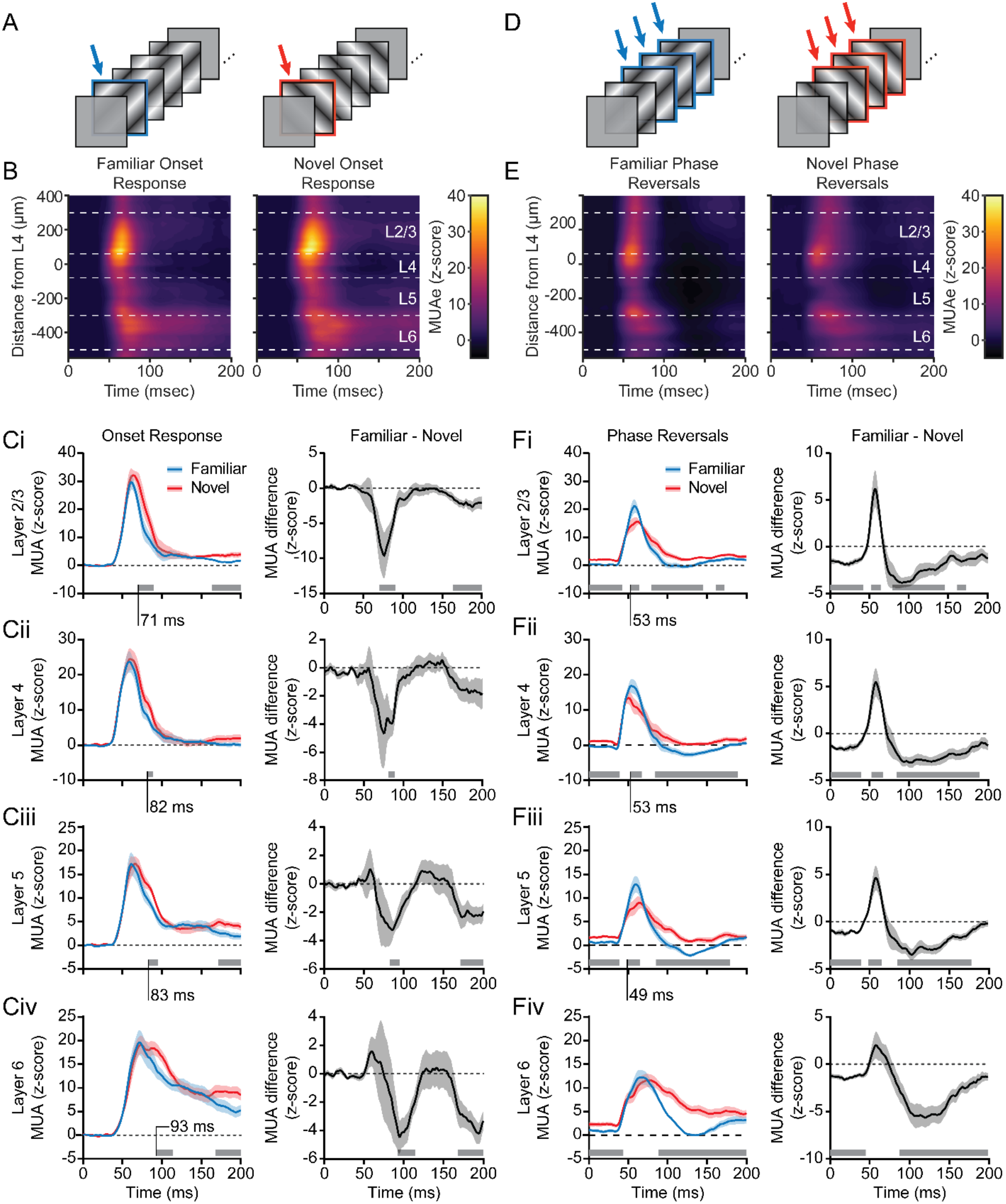
MUA elicited by familiar and novel stimuli differs on the very first stimulus of a block, with differences emerging earliest in superficial layers. (**A, D**) MUA elicited by familiar (blue) and novel (red) stimuli was compared for either the first stimulus of each block (**A**, onset response) or the average of stimuli 2-4 of each block (**D**, phase reversals). (**B, E**) Plots of z-scored MUA envelopes (MUAe) across cortical layers for the onset response (**B**) and phase reversals (**E**). Familiar responses are on the left, novel responses are on the right. Lighter colors indicate greater MUAe relative to baseline. Approximate layer boundaries are indicated by white dashed lines, with layer labels on the right. (**C, F**) Average z-scored MUA ± SEM across all mice for onset responses (**C**) and phase reversals (**F**). Each row uses the average z-scored MUA from all electrodes within L2/3 (**Ci, Fi**), L4 (**Cii, Fii**), L5 (**Ciii, Fiii**), and L6 (**Civ, Fiv**). Subplots on the left show familiar (blue) and novel (red) MUA, and subplots on the right show the familiar-minus-novel difference (grey). Time periods of at least 8 ms with a statistically significant familiar-novel difference (paired *t*-test across mice, uncorrected for multiple comparisons, *p* < 0.05) are indicated by the grey bars at the base of each plot in (**C**) and (**F**). *n* = 9 mice.

Notably, the period of increased firing was slightly longer for the onset of novel stimuli relative to familiar stimuli (**Fig 4B**), which manifested as a familiar-novel difference that emerged at different times for each cortical layer (**Fig 4C**). Similar to what was observed for the VEP, L2/3 showed the earliest statistically significant familiar-novel difference (71 ms after stimulus onset, **Fig 4Ci**), quickly followed by L4 (82 ms, **Fig 4Cii**) and L5 (83 ms, **Fig 4Ciii**), and slightly later by L6 (93 ms, **Fig 4Civ**). The speed with which the familiar-novel difference in the zMUA emerged following block onset indicates that novelty detection within V1 occurs much faster than previously appreciated. Moreover, the increase of the latency of differential responses from superficial to deeper cortical layers is consistent with differential responses to familiar and novel stimuli arising in the superficial layers of V1 and being inherited by the infragranular layers.

Changes in zMUA elicited by phase-reversals of familiar and novel stimuli (**Fig 4D**) differed qualitatively from the onset response. It has previously been shown that firing rates across cortical layers decrease between phase-reversals for familiar stimuli relative to novel stimuli (Hayden et al., 2023), which we also observed. This relative suppression of activity for familiar stimuli is overcome during the evoked transient, and the evoked zMUA response for familiar stimuli surpasses the response to novel stimuli (**Fig 4E-F**). The time at which the familiar zMUA response is detectably larger than the novel response in each layer matches closely with the time at which the VEP differs for familiar and novel phase reversals for L2/3 (53 ms after presentation, **Fig 4Fi**), L4 (53 ms after presentation, **Fig 4Fii**), and L5 (49 ms after presentation, **Fig 4Fiii**). L6 (**Fig 4Fiv**) does not show a statistically larger zMUA peak for familiar phase reversals, in line with the lack of a significant difference in the negative component of the VEP in L6. Notably, unlike stimulus onsets where the latency of differential responses was ordered in a clear layer-specific sequence, the differential responses to phase-reversals occur at approximately the same time across L2/3, L4, and L5.

### Familiar/novel information in MUA emerges by 73 ms in deep L2/3

Both the VEP (**Fig 3C**) and zMUA (**Fig 4C**) show that the latency of differential responses to the onset of familiar/novel blocks varies progressively across layers. However, they are both derived from statistical averaging of measurements over multiple trials. To provide robust information for downstream processing, the variability in these measures must be small in comparison to their mean strength. Decoding offers a method to quantify stimulus-specific information content in signals. We therefore used trial-wise decoding to develop Information Wavefront Analysis (IWA), a technique that estimates how quickly information about familiarity becomes decodable at each cortical depth (**Fig 5A**).

**Figure 5.**
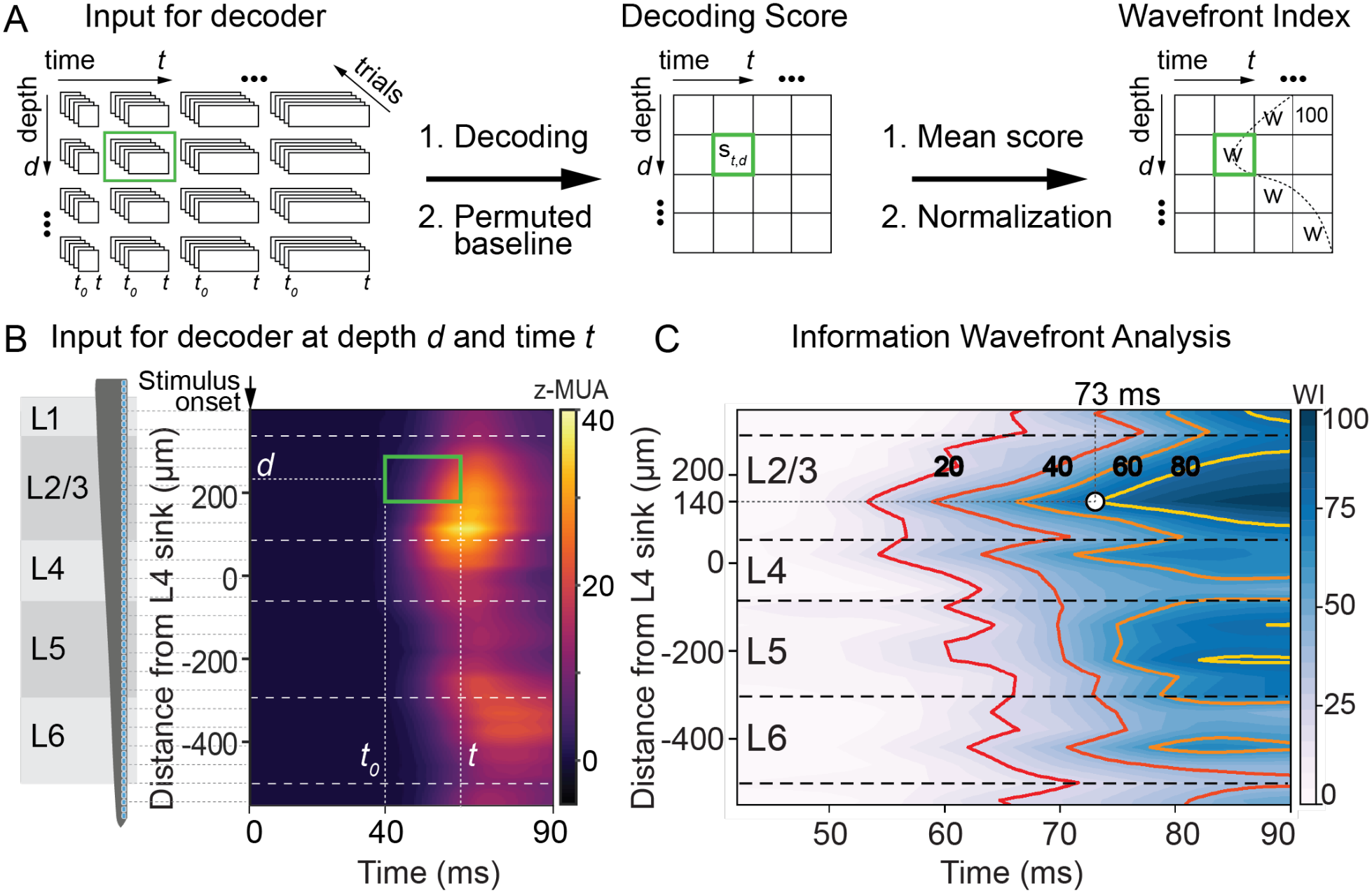
Rapid decoding of familiarity, led by L2/3. **(A)** Processing pipeline for Information Wavefront Analysis (IWA). For each animal, stimulus-locked z-scored multiunit activity (zMUA) was used to train a grid of decoders spanning cortical depths and timepoints. The decoder at depth *d* and timepoint *t* received the stimulus-locked zMUA trace from the electrode at depth *d* over the window (*t_0_*, *t*), where *t_0_* is an anchor point. A sample input for the decoder at (*d*, *t*) is outlined in green. Decoding scores were computed as the relative improvement over a permuted (shuffled-label) baseline, averaged across animals, and normalized to the maximum score across all depths and timepoints to obtain the Wavefront Index (WI), where WI = 100 corresponds to the maximum information across cortical depth and time. Information wavefronts (equi-WI contours) connect all depths sharing a given WI. **(B)** Input selection for a single decoder. Recordings with contacts spanning the entire V1 depth were used as input for IWA. For the decoder at depth *d* and timepoint *t*, input was constructed by extracting the stimulus-locked zMUA trials from the electrode at depth *d* over the window from 40 ms to *t* ms. **(C)** Information Wavefront Analysis. IWA was conducted on time-windows of increasing length, anchored at 40 ms and extending up to 90 ms post-stimulus onset. The WI map across the full V1 depth over 40-90 ms is shown. Contours denote 20% (red), 40% (vermilion), 60% (orange), and 80% (yellow) WI levels. The shortest latency on the 80% wavefront (white dot) occurred 140 µm above the deepest L4 sink (as indicated by current-source density analysis, **Fig 2D**) at 73 ms post-stimulus, indicating that familiarity can be decoded rapidly, with deep L2/3 leading the information wavefront.

IWA rests on the intuition that stimulus-specific information in evoked cortical responses grows monotonically with time. Decoders trained on successively longer windows of stimulus-locked data will therefore show scores that increase with window length. By training decoders on signals from different cortical depths, we can thus estimate the speed at which stimulus-specific information accumulates at each depth. We decoded zMUA in time-windows of increasing duration, beginning at 40 ms and ending at 90 ms (**Fig 5B**). By connecting the latencies at which similar average decoding scores were achieved at different cortical depths, we then constructed *information wavefronts* showing how quickly information about familiarity/novelty becomes available across cortical depth (**Fig. 5C**). The analysis revealed that the shortest latencies for familiar/novel discrimination appear about 140 μm above the L4 current sink revealed by the CSD (**Fig 2D**), localizing the earliest discrimination to deep L2/3. At this depth, information wavefronts reached 80% of maximal decoding by 73 ms. Wavefronts in the deeper layers lagged behind the supragranular layers by 10 ms or more.

## Discussion

The prevailing view of SRP has been that differential responses to familiar and novel stimuli are absent at stimulus onset, requiring at least one phase-reversal to manifest. Our results suggest that this view reflects the readouts used rather than the underlying physiology. Previous studies compared transient response magnitudes, either peak-to-peak VEP amplitudes or calcium transient amplitudes, between the first and later phase reversals of a block, and we likewise found no familiar-novel difference in L4 VEP magnitude at block onset (**Fig 2G**). Our calcium imaging and laminar probe data reveal, however, that novelty detection does emerge rapidly after exposure to the very first stimulus of a block. At block onset, this novelty response manifests as a relative temporal *broadening* of the initial negative-going VEP component (**Fig 3**) and of the multiunit firing envelope (**Fig 4**), rather than a change in peak amplitude. Readouts that reduce each response to a single amplitude can therefore miss changes in response timing, masking the true speed of novelty detection.

Previous studies have provided strong evidence that SRP is induced by modification of excitatory synapses via a mechanism shared with canonical long-term potentiation (Cooke and Bear, 2010, 2014), but precisely where in the circuit these synapses reside has been obscure (Montgomery et al., 2021). The timing of novelty discrimination in cortical responses is informative. In our recordings, multiunit activity began rising ∼40 ms after stimulus onset in all layers, peaking at ∼60-70 ms (**Fig 4C**), in agreement with previously reported V1 response latencies (Siegle et al., 2021). The familiar and novel stimuli could be discriminated in deep L2/3 by 73 ms (**Fig 5C**), within ∼10 ms of this peak. This rapid timing suggests that plasticity occurs at synapses directly targeting these neurons. This could reflect potentiation of thalamocortical synapses directly onto L2/3 pyramidal neurons (Ji et al., 2016; Balcioglu et al., 2023), potentiation of intracortical L4 to L2/3 synapses (Hage et al., 2022), or a combination. In either case, localizing the site of plasticity to L2/3 reconciles pharmacological and genetic evidence that SRP requires NMDARs in V1 generally (Frenkel et al., 2006; Cooke et al., 2015) but is not abolished by their selective knockout in L4 (Fong et al., 2020). To account for the finding that familiar stimuli evoked shorter-duration rather than larger-magnitude onset responses (**Figs 3B, 4B**), we posit that the consequence of this potentiation would likely be the rapid recruitment of feedback inhibition that curtails activity. Increased recruitment of somatostatin-expressing (SOM+) interneurons is an appealing hypothesis, since in V1 they are driven by L2/3 pyramidal neurons (Adesnik et al., 2012) and are more active during familiar than novel stimuli (Hayden et al., 2021). Recording from or manipulating these neurons during the onset response will be required to test this possibility.

Our findings do not support previous models of SRP proposing that the earliest familiar-novel differences occur in L6 and are amplified via corticothalamic feedback that promotes burst firing in the lateral geniculate nucleus (LGN) in response to phase-reversals of familiar stimuli (Montgomery et al., 2021). Multiunit activity shows emergence of familiar-novel differences that lag all other layers (**Fig. 4C**). Rejection of this model is further indicated by the finding that elimination of stimulus evoked burst firing by local genetic deletion of T-type calcium channels in the LGN has no effect on SRP expression (Echavarri-Leet et al., 2025).

Block onsets and phase reversals drive different cortical responses, likely due to differences in the state of the network when visual information arrives. At *block onset*, when familiar and novel blocks start from the same grey-screen baseline, familiar-novel differences appeared shortly after the peak of the evoked response and progressed from supra- to infragranular layers (**Figs 3, 4**). In contrast, steady-state firing preceding each *phase reversal* was lower for familiar than for novel stimuli in every layer (Fig 5, Hayden et al., 2023), which may reflect a sustained inhibitory tone driven by SOM+ interneurons (Hayden et al., 2021). Each reversal then evoked a response that began ∼40 ms later in all layers, and the familiar-novel difference emerged on the rising phase of this response nearly simultaneously across L2/3, L4, and L5 (45-53 ms; **Figs 3F, 4F**). Because this difference in network state is already present in each layer, it need not propagate from layer to layer and can be expressed in each layer as soon as the evoked response arrives. SRP has classically been measured as VEP magnitude across many phase reversals (Frenkel et al., 2006; Cooke et al., 2015). In our data, the familiar-novel difference in VEP magnitude emerged only after the first stimulus of each block, resulting from a decrease in the VEP to novel, but not familiar, stimuli after the initial response (**Fig 2F**), in line with reduced within-block adaptation to familiar stimuli (Kim et al., 2020; Chaloner and Cooke, 2022). Classically measured SRP may therefore largely reflect this state-dependent expression, whereas the onset response reveals where familiarity is first detected.

We developed IWA to quantify when familiar-novel information becomes available at each cortical depth. While decoding in discrete temporal windows provides statistical discrimination of instantaneous cortical activity within the window, it does not capture the trajectory of aggregate information as it propagates across the cortical depth. IWA instead decodes from windows of increasing length that all begin at the same time, approximating the information available to a hypothetical downstream reader that integrates activity over time. Connecting the times at which decoding reaches a given level of the Wavefront Index across depths then shows where information accumulates first (**Fig 5A**). Using IWA, we found that familiar-novel information accumulated fastest in deep L2/3, reaching 80% of maximal decoding by 73 ms (**Fig 5C**). Beyond SRP, IWA offers a general approach for identifying where in the cortical column stimulus-specific information first becomes available and may be applicable to laminar recordings from other areas species.

Our results show that novelty detection in V1 occurs remarkably rapidly, with familiar-novel information emerging in L2/3 by ∼73 ms after stimulus onset, within the initial cortical response. This speed places the relevant plasticity at an early stage of cortical visual processing, most likely at synapses directly targeting L2/3 neurons. Because L2/3 is a major source of V1 output to higher visual areas, the signals these areas receive may already distinguish familiar from novel stimuli. SRP is also expressed differently across layers, cellular compartments, and network states. Together, the speed and laminar organization of SRP suggest that it is not simply a store of past experience but an early stage of visual processing that allows the cortex to discount the familiar and prioritize the novel within tens of milliseconds of a stimulus appearing.

## Acknowledgments

This work was supported by NIH R01 EY023037, DOE DE-SC0022997, and the Picower Institute Innovation Fund.

